# Enhanced Binding Affinity Prediction via Transformer-Based Protein Embeddings and Ensemble Learning

**DOI:** 10.64898/2026.12.27.777000

**Authors:** Muhammad Ismail, Abdul Majid, Muhammad Usman Hashmi

## Abstract

In the establishment of the efficacy of protein and ligand interactions, Binding Affinity Prediction plays a key role. It is very important in the discovery of drugs and development of therapeutic agents. The paper has introduced a novel hybrid ensemble learning architecture in the protein-ligand affinity prediction technique, wherein the ProtT5 protein embedding and Morgan molecular fingerprint are used in representing the ligands. The protein sequence embedding and 2,048-bit Morgan Fingerprints were used to embed the protein sequences and capture the ligand structures, respectively. The ensemble method demonstrated the best performance in the case of a Random Forest regressor, with encoded data by the T5 Transformer model, with *MSE* = 0.5678, *R*^2^ = 0.6062, *MAE* = 0.3246 and *Pearson correlation* = 0.7787 on the Devis Dataset benchmark. We are unique in that our approach is a hybrid of protein sequence embeddings and offline frozen random forest regression, which augments accuracy capability as the datum is complexly interdependent and many-way in nature. Random Search was used to hyperparameter tune and ProtT5 embeddings using Morgan Fingerprints were used to represent ligands and proteins respectively. Over other older models that make use of rudimentary Rand Forest and SVR, the model boasts of better accuracy, interpretability, along with a reduced complexity in input requirements; just protein sequences and SMILES strings. Here, the interplay between advanced embeddings and classical machine learning methods are harnessed to improve the accuracy and interpretability of the model. Altogether, the analysis has shown that protein embeddings on the basis of transformer and lightweight ensemble learning offer an accurate, understandable, and computationally efficient architecture as a method of predicting the affinity between proteins and ligands.

## 1.0 Introduction

Accurate estimation of protein-ligand binding affinity remains a challenge in drug discovery and development [1]. It relies on various computational methods such as. Binding affinity quantifies the strength of a protein-ligand interaction and it is related to the compound potency, selectivity, and its biological activity [2].

The binding affinity estimation attempts to model the protein-ligand interactions at the molecular level using structure-based methods such as molecular docking and molecular-dynamics simulations [3, 4]. These methods evaluate affinity in 3D representations of the complex [2, 5]. However, these methods also have shortcomings including (i) the dependence on crystallographic or cryo-EM structures which are not always available for most targets, (ii) the prohibitive computational costs generally capture the entire conformational space of macromolecules, and (iii) the error occurrence due to the scoring functions or force fields that lead to predictive error in estimating affinity values [3]. However, sequence-based methods have attempted to address these challenges. The early ML methods employed the combination of handcrafted descriptors of proteins using the physicochemical properties of the constituent amino acids, the topological indices and fingerprints of ligands [6]. These descriptors were fed to classical regressors such as Support Vector Regression (SVR) and Random Forest, etc. [7, 8]. These regression models estimate affinity without 3D molecules and can model the complex data features efficiently [6, 9].

In this scenario, deep learning models, particularly convolutional neural networks (CNNs), are employed for drug-target interaction (DTI) prediction [10]. Some approaches have used molecular and protein as image-like inputs. This allow two-dimensional convolutional filters to capture spatial patterns [11, 12]. Other approaches employed one-dimensional convolutions directly to encoded protein sequences and SMILES strings. For example, DeepDTA [13] have used separate CNN blocks to learn representations from raw protein sequences and SMILES strings for binding affinity prediction. How ever, in DeepConv-DTI [14], researchers have applied convolutional filters of varying lengths across entire protein sequences to capture local residue patterns corresponding to their binding sites.

Later study extended these architectures in several directions, for example, GraphDTA combined CNNs for protein sequences and graph neural networks for molecular graphs [15]. Other work focuses to improve the modelling of protein sequences. The WideDTA model has represented proteins and ligands as sets of “words” as short subsequences instead of single characters [16]. In another work, DeepAffinity has combined the recurrent and convolutional networks with attention mechanisms to capture dependencies along protein sequences with improved interpretability [17]. However, these networks are not focused on the key features driving drug-target interaction and they offer limited interpretability [1]. They also have difficulty in capturing long-range dependencies in protein sequences [18]. They also require high computational resources [1].

Recently, self-attention and transformer architectures have transformed sequence representation learning [18]. In this perspective, Protein language models such as ESM [19], ProtBERT, and ProtT5 [20] are developed. they are trained without supervision on millions of sequences. They embed protein sequences into dense vectors to capture evolutionary and structural information. They supports tasks such as secondary structure prediction and functional annotation [19, 20]. These embeddings have also been combined with graph-based neural networks for ligands in affinity prediction [15]. They have strong results across multiple benchmarks [21].

Large-scale protein language models have shown that unsupervised pretraining can encode biologically meaningful structural and functional information. Rives et al. reported that ESM trained on up to 250 million protein sequences captured features related to secondary structure, protein contacts, and function [19, 21]. On the TAPE benchmark, Rao et al. found that self-supervised embeddings improved downstream performance and that simple predictors could remain competitive when supplied with high-quality representations [22]. Stärk et al. [23] reported strong subcellular-localisation performance with LightAttention, a lightweight model built on PLM embeddings, while DeepDTA used CNNs on protein sequences and SMILES and outperformed KronRLS and SimBoost on concordance index [9, 13, 24]. These findings motivate the present use of expressive pre-trained protein representations with comparatively simple downstream learners.

Predictive accuracy has been improved by combining multiple models in ensemble frameworks [25]. Random Forests and tree-based learners like XGBoost deal with bias and variance, while stacking and voting can improve robustness by combining complementary learners [8, 26, 27]. Despite more recent studies on DTI, few have attempted leveraging ensemble strategies on high dimensional transformer-powered embeddings.

Despite these advances, several gaps remain. Only a limited number of affinity-prediction studies have incorporated pre-trained protein language models, and their performance, particularly under cold-start settings, still needs improvement [1, 9]. Most existing approaches also depend on large, complex deep-learning architectures that demand substantial computational resources and offer limited interpretability. In addition, the combination of protein-transformer embeddings with ensemble regression for binding-affinity prediction remains relatively underexplored. To address these gaps, this study proposes a lightweight and interpretable framework that couples ProtT5 embeddings with Morgan molecular fingerprints [28] and a Random Forest regressor [8], and evaluates it under both warm-start and cold-start settings.

This study aimed to systematically evaluate protein-ligand binding-affinity prediction by combining ProtT5 sequence embeddings with ligand Morgan fingerprints [28] and lightweight ensemble regressors. Specifically, the objectives were to (i) evaluate transformer-derived protein embeddings for continuous affinity estimation without an end-to-end deep architecture, (ii) examine whether classical ensemble learners remain competitive when paired with rich protein representations, and (iii) incorporate SHAP-based interpretation [29, 30] of influential protein and ligand features. Together, these elements provide a simpler, open, and computationally efficient alternative to deep end-to-end binding-affinity models.

## 2.0 Methodology

The general process of the methodology is organized in the form of a pipeline aimed at the reproducibility and consistency of the results across models. In particular, the content of the workflow is: (1) data collection and preprocessing, (2) ligand representation, (3) using Morgan fingerprint generation, (4) protein sequence embedding with the ProtT5 transformer model, (5) concatenation of the representations of the ligand and protein, (6) dataset division into training set, validation set, and test set, (7) training the model in different classical, ensemble, and deep learning architectures, (8) hyperparameter optimization by a randomized search, and (9) model assessment and interpretability by standard regression metrics.

### 2.1 Data Collection and Preprocessing

The dataset for the current analysis is obtained from the Davis dataset which holds data on ligand-protein binding affinities. Each data point comprises of (a) Ligand SMILES notation, the SMILES code for the ligand and (b) Protein Sequence, the receptor’s protein amino acids sequence. Binding affinity is the one of the dependent variables we intend to model. The data preparation processes involve the encoding and normalization of features to make them suitable for training a model.

#### 2.1.1 SMILES to Fingerprint Conversion

The Morgan Fingerprint method is used to convert the ligand’s SMILES notation to a fingerprint representation that is commonly used in cheminformatics to encode molecular structures [19]. The formula for generating a fingerprint from SMILES is

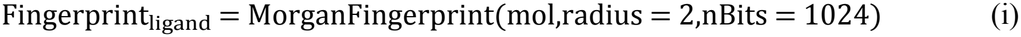

Where, *mol* is the molecule generated from the SMILES string, radius defines the neighborhood of atoms around each atom and *nBits* specifies the length of the binary vector (1024 bits).

In this study, we present the hybrid ensemble framework (see Figure 1) which incorporates:

i. Morgan fingerprints representing ligands, which capture local topological structures.
ii. Embedding ProtT5 protein sequences which encodes the context and long-range interactions of proteins.
iii. Ensemble regressors (RF, XGBoost, Stacking and others) that combine multiple learners to enhance robustness and generalization by aggregating diverse learners.

**Figure 1:**
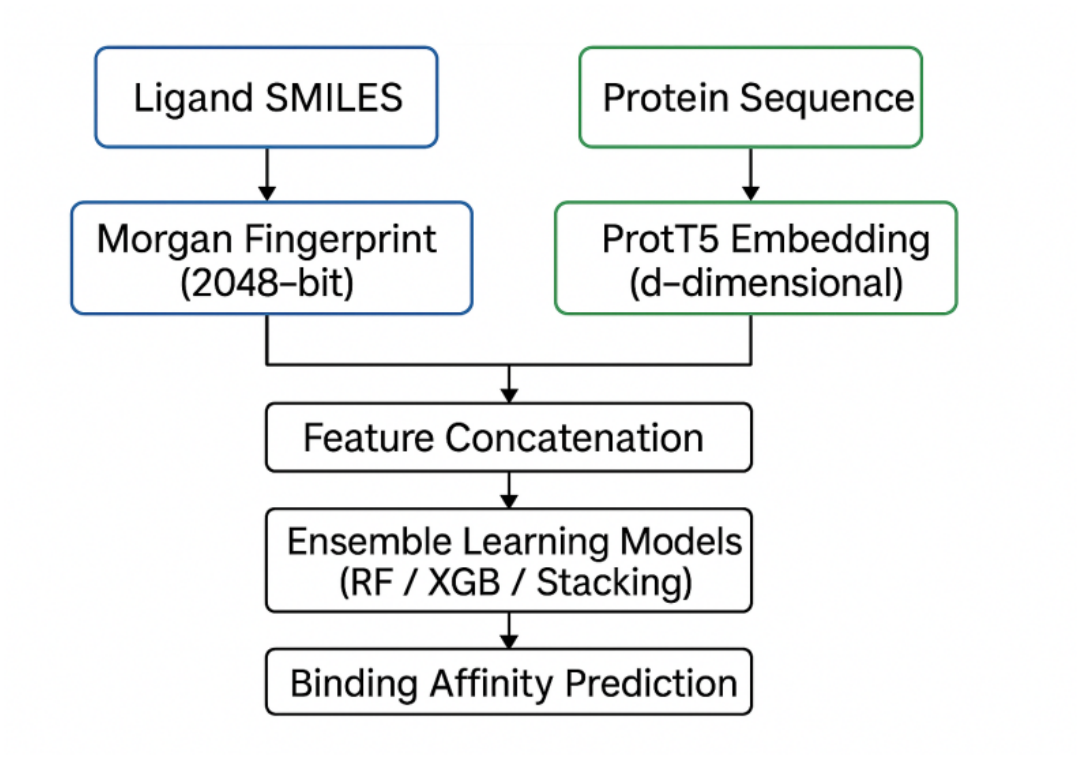
Overview of the end-to-end pipeline for predicting protein-ligand binding affinity. Ligands are encoded as 2048-bit Morgan circular fingerprints (radius 2) using RDKit. Protein sequences are encoded via the ProtT5 transformer; residue-level L×1024 embeddings are mean-pooled to a single 1024-dimensional vector per protein. The two representations are concatenated into a 3072-dimensional feature vector fed into Random Forest, ensemble, and deep-learning regressors. Outputs are continuous pKd binding-affinity predictions evaluated on the Davis dataset.

As with other traditional approaches, our framework is structure-free, computationally lightweight, and unifies state-of-the-art sequence embeddings to address feature expressiveness, model stability, and accuracy.

#### 2.1.2 Protein Sequence Encoding

Each protein sequence is converted into a numerical representation through one-hot encoding or ProtT5 embeddings. For one-hot encoding, the sequence is mapped to a vector, where each position corresponds to an amino acid

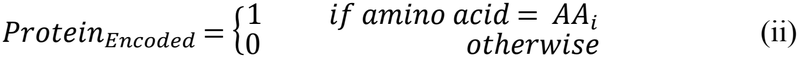

Where *AA_i_* is the i-th amino acid in the sequence. Alternatively, ProtT5 embeddings are generated using a pre-trained model, converting each protein sequence into a fixed-length vector representation.

#### 2.1.3 Data Scaling

Standard scaling is applied to normalize the features [20]. This is performed using the Z-score formula:

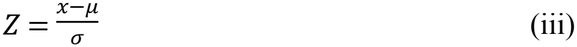

Where, *x* is the feature value, *μ* is the mean of the feature and *σ* is the standard deviation.

### 2.2 Data Splitting

To provide enough data to optimize the model and to evaluate the model, this dataset was randomly split into the following subsets (70, 15, and 15) training, validation and test. Although random splitting can be used as a frequent choice in the binding affinity prediction, it can allow an overlap of a ligand or a protein in subsets as part of a set set; this can lead to light leakage of information. However, this approach allows the establishment of uniform benchmarking in various models in the same evaluation protocol. Stricter splitting schemes, like cold-protein or cold-ligand splits of the evaluation of generalization to invisible molecular objects, will be studied in future.

### 2.3 Model Development

The models are built to predict the binding affinity. A variety of machine learning algorithms is applied for each model. Each model makes use of input features to forecast the value of the target variable.

#### 2.3.1 Random Forest (RF)

Random forests use the ensemble learning technique whereby numerous decision trees are built. Predictions are made by taking the mean of the predictions from all the trees [21].

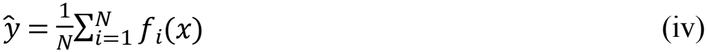

Where *f_i_*(*x*) the prediction from i-th tree, N is is the number of trees. Random Forest is a type of ensemble methods that builds several decision trees during the training time and enhances examination and also decreases overfitting and improves the precision through averaging trees. It is especially useful in complex and nonlinear connections within data like the interaction features formed on ligand smiles together with protein sequence. Some hyperparameters that were optimized in this case included n estimates (number of trees) and max depth (maximum depth of each tree) where depth was set toNone and 10 and 20 and the amount of trees were set to 50, 100, 200 that yielded the best balanced bias variance tradeoff.

#### 2.3.2 Support Vector Regression (SVR)

IT attempts to find the hyper-plane in high dimensional space that is best fit the data [22]. The decision function is represented by

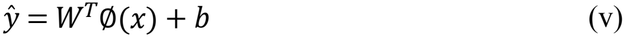

In this case ∅(x) is mapping functionality that transforms the input data to higher dimensional space, W is weight and b is bias. Support Vector regressor (SVR) make use of the support vector machine concepts, which relate to regression and attempts to model a relationship within a specific error threshold e which best characterizes the data. It works well with the problems involving large number of features and it is able to parametrize the nonlinear relationships with the help of kernels. The regularization parameter C and the epsilon margin epsilon were used with the parameters of C being 0.1, 1, 10 and epsilon being 0.01, 0.1, 1 and with these parameters the tuning process was optimized by balancing the model complexity and the model training error.

#### 2.3.3 K-Nearest Neighbor (KNN)

It makes predictions based on the average of the nearest neighbors, computes different distance formulas, mostly used Euclidean distance formula

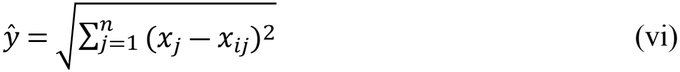

Where, *ŷ* is the Euclidean distance between the input x and the i-th training sample *x_i_*, n is the number of features. *x_j_* is the value of the j-th feature of the input point x, and *x_ij_* is the value of the j-th feature of the i-th sample in the training set [23]. Under K-Nearest Neighbors (KNN) regression, the prediction value is determined according to the mean of the target values of K-Nearest Neighbors in the feature space. KNN regression is based on the assumption that when similar inputs are used, similar outputs will be expected; therefore the model is easy to understand. The parameter that was varied in this instance was the number of neighbors (n_neighbors), and was tested to be 3 and 5 as well as 10 to ascertain the optimal number of neighbors to use so as to capture local trends without giving unnecessary noise.

#### 2.3.4 Gradient Boosting Regressor (GBR)

It builds models sequentially, all correcting the errors of last models. The formula for updating the prediction in the m-th step is

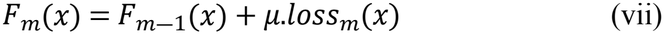

Where, *F_m_*_―1_(*x*) is prediction from last model, *μ* is learning rate and *Loss_m_*(*x*) is loss function of current model. Gradient Boosting Regressor builds the ensemble of weak prediction trees sequentially, in which the next tree tries to correct the errors of the previous ones. This depth methodology uses complicated associations of the data, because the technique refines the forecast through continuous repetition. During tuning of the model, it was maximized with n stages of boosting (nestimators) of 50, 100 and 200 and with learning rate (learning rate) of 0.01, 0.1 and 0.2, so the model can have an opportunity to balance learning rate and overfitting.

#### 2.3.5 Stacking Regressor

It includes combining the predictions from different base models and utilizing these as inputs to the meta model The final prediction is made by the meta model that learns from the outputs of base models. The formula for the prediction is

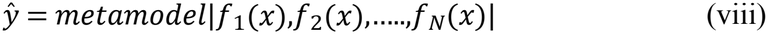

Where *f_i_*(*x*) is output from the base models. Table 1 shows that the study incorporated ensemble algorithms to enhance the prediction accuracy of binding affinity. In particular, a stacking regressor was developed on the Random Forest (RF) base model that incorporated Support Vector Regressor (SVR), K-Nearest Neighbor (KNN), Gradient Boosting Regressor (GBR), XGBoost (XGB), and Multi-Layer Perceptron (MLP). All the base models were trained independently to give their predictions which were then used as features to the final meta-model. For this task, the meta-model was a Random Forest regressor which included the predictions of base learners to give a better prediction. The stacking regressor were more powerful than their simpler counterparts because the different base learners gave different perspectives that improved the overall prediction of the model. Automated model evaluation with the parameter n-jobs=-1 stimulated parallel computation which strengthened resource optimization for training and prediction.

**Table 1:** Hyperparameters used for different models, including classical machine learning models, ensemble regressors, and hybrid deep learning architectures.

| **Model** | **Key Parameters** | **Parameter Values** |
|---|---|---|
| Random Forest | Number of Trees (n_estimators) | 50, 100, 200 |
|  | Maximum Tree Depth (max_depth) | None, 10, 20 |
|  | Minimum Samples for Split (min_samples_split) | 2, 5, 10 |
|  | Random Seed | 42 |
| Support Vector Regressor (SVR) | Regularization Parameter (C) | 0.1, 1, 10 |
|  | Epsilon | 0.01, 0.1, 1 |
|  | Kernel Type | Linear, RBF, Polynomial |
|  | Gamma | Scale, Auto |
|  | Random Seed | 42 |
| K-Nearest Neighbors (KNN) | Number of Neighbors | 3, 5, 10 |
|  | Weight Function | Uniform, Distance |
|  | Search Algorithm | Auto, Ball Tree, KD Tree, Brute |
|  | Distance Power (p) | 1, 2 |
|  | Distance Metric | Minkowski, Euclidean |
| Gradient Boosting Regressor | Number of Estimators | 50, 100, 200 |
|  | Learning Rate | 0.01, 0.1, 0.2 |
|  | Maximum Depth | 3, 5, 10 |
|  | Minimum Samples Split | 2, 5, 10 |
|  | Random Seed | 42 |
| XGBoost Regressor | Number of Trees | 50, 100, 200 |
|  | Learning Rate | 0.01, 0.1, 0.2 |
|  | Maximum Depth | 3, 5, 10 |
|  | Minimum Child Weight | 1, 5 |
|  | Objective Function | reg:squarederror |
|  | Random Seed | 42 |
| Neural Network (MLP) | Hidden Layer Structure | (50), (100), (100, 50) |
|  | Maximum Iterations | 500, 1000 |
|  | Activation Functions | ReLU, Tanh |
|  | Optimizers | Adam, SGD |
|  | Learning Rate Strategy | Constant, Adaptive |
|  | Random Seed | 42 |
| Stacking Regressor | Base Models | RF, SVR, KNN, GBR, XGB, MLP |
|  | Final Estimator | Random Forest |
|  | Parallel Jobs | -1 |
| Voting Regressor | Base Models | RF, SVR, KNN, GBR, XGB, MLP |
|  | Parallel Jobs | -1 |
| Hybrid CNN–LSTM Model | CNN Layers | Conv1D (64 filters, kernel size 3), ReLU, Batch Normalization |
|  | LSTM Layers | Bidirectional LSTM (128 units), Dropout 0.3 |
|  | Embedding Layer | Input Dim: 21, Output Dim: 128 |
|  | Optimizer | Adam (learning rate 0.0001) |
|  | Loss Function | Mean Squared Error (MSE) |
|  | Training Setup | 50 epochs, batch size 32 |
|  | Learning Rate Scheduling | ReduceLROnPlateau |

#### 2.3.5 Voting Regressor

The voting takes the average of prediction from the multiple models and give the output.

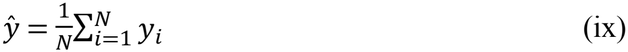

Where, ***y_i_*** is the prediction from the i-th base model and N is the number of base models. The base models (RF, SVR, KNN, GBR, XGB, and MLP) were used in a voting regressor. Different from stacking, the voting regressor generates a consensus prediction by averaging the predictions from all models. This particular ensemble method is simple yet powerful as it draws on the heterogeneity of the base learners, increasing the model’s stability while diminishing variance. The option for parallel processing (n_jobs=-1) was similarly included to accelerate computation time.

Every model was tuned utilizing hyperparameter RandomizedSearchCV, which examines a specified region by randomly sampling a certain number of parameter settings. This method is more effective in terms of balance between exploration and computational cost than grid search in exhaustive mode, particularly when dealing with vast parameter spaces. For every model, 50 iterations of 3-fold cross-validation along with a performance evaluation aimed at lowering the mean squared error were conducted. The optimal combinations of hyperparameters for every model were then assessed in the test set to ascertain the enhancements in the model’s accuracy and generalization capability (see Table 1).

#### 2.3.6 LSTM – CNN Hybrid Model

The Hybrid LSTM-CNN model was achieved in capturing spatial and sequential characteristics of ligand-protein binding affinity data. This model utilizes a combination of Convolutional Neural Networks (CNN) and Bidirectional Long Short-Term Memory (BiLSTM) layers. The CNN part of the model that deals with the molecular fingerprints of the ligands extracts spatial features while the BiLSTM layers that deal with the sequences of the proteins model the long-range dependencies. The CNN architecture starts with two 1D convolutional layers performed one after the other. Each of these layers contain 64 filters with a kernel of 3 and take in ReLU as their activation function. These are passing batch normalization layers and then getting strided into a flattened layer which acts as a dense distal representation of the ligands features. An embedding layer is used to encode the protein sequences with an input dimension of 21 (for the amino acids and padding) and 128 as the output embedding size. The embedding is further passed down to two stacked BiLSTM layers to capture the bidirectional dependencies in the protein sequence; each layer is composed of 128 units. Inbetween the LSTM layers, the use of dropout of 0.3 leads to less overfitting (see Table 1).

The fully connected dense layer with 128 neurons and a ReLU activation is associated with the input spatial ligand features and sequential protein features concatenation. Another dropout layer at 0.3 rate is added before the final output layer, which produces a regression output through a single neuron dense layer. The model was compiled with an Adam optimizer and a learning rate of 0.0001, then trained for 50 epochs with a batch size of 32. This architecture combines the strengths of CNNs for capturing spatial representations of molecules with BiLSTMs for learning dependencies in protein sequences, which improves predictive performance for ligand-protein binding affinity across differing data modalities.

#### 2.3.7 Random Forest Model with ProtT5 Embedding

The Random Forest model was created by combining ligand molecular fingerprints with protein embeddings extracted from the ProtT5 transformer model—marking the model’s entry into the realm of machine learning— which was trained on vast protein sequence databases. Ligands were encoded as binary Morgan fingerprints of radius 2 with bit vector size 2048, containing compact structural information. The protein sequences were split into single amino acids, and their corresponding embeddings were produced by processing them through the ProtT5 encoder powered by T5Tokenizer. In order to enhance speed, the embeddings were stored for future access. For each sample, the input feature vector was generated through concatenation of the fingerprint of the ligand with the ProtT5 protein embedding. In this case, the Random Forest regressor was set up with 100 decision trees (n_estimators=100).

Each decision tree was independently trained on random subsets of their corresponding features and data points. These characteristics enabled higher prediction accuracy while minimizing overfitting, by utilizing the ensemble learning principle. This enhances the model through the Random Forests’ reliable performance in handling elevated dimensionality and heterogeneous data, as well as pretrained protein sequence embeddings from ProtT5 protein models, making the model proficient for binding affinity prediction (see Table 1).

### 2.4 Data Visualization

#### 2.4.1 Feature Importance

The importance of feature graph extracting information from Random Forest model: defined parameters and how each is relevant in predicting values for features 519, 1081 and 1940 distinguishing the former as masterpiece of the above features. Importance value of F569, unbiased, is arbitrary but as the greatest feature (see figure 2). Along with arbiters importance are also horizontal bars that represent the value in regard to feature merit whereby querying and shows beyond representing means estimating and portraying picture upon which retrieve various other useful. Great worth of help in finding the features before wide empty analytical that the models look the models help set. In principle, enable spacing fundamental merit reduction defining block in setting streamline decision modeling features graph artificial intelligence provides profound aid [24].

**Figure 2:**
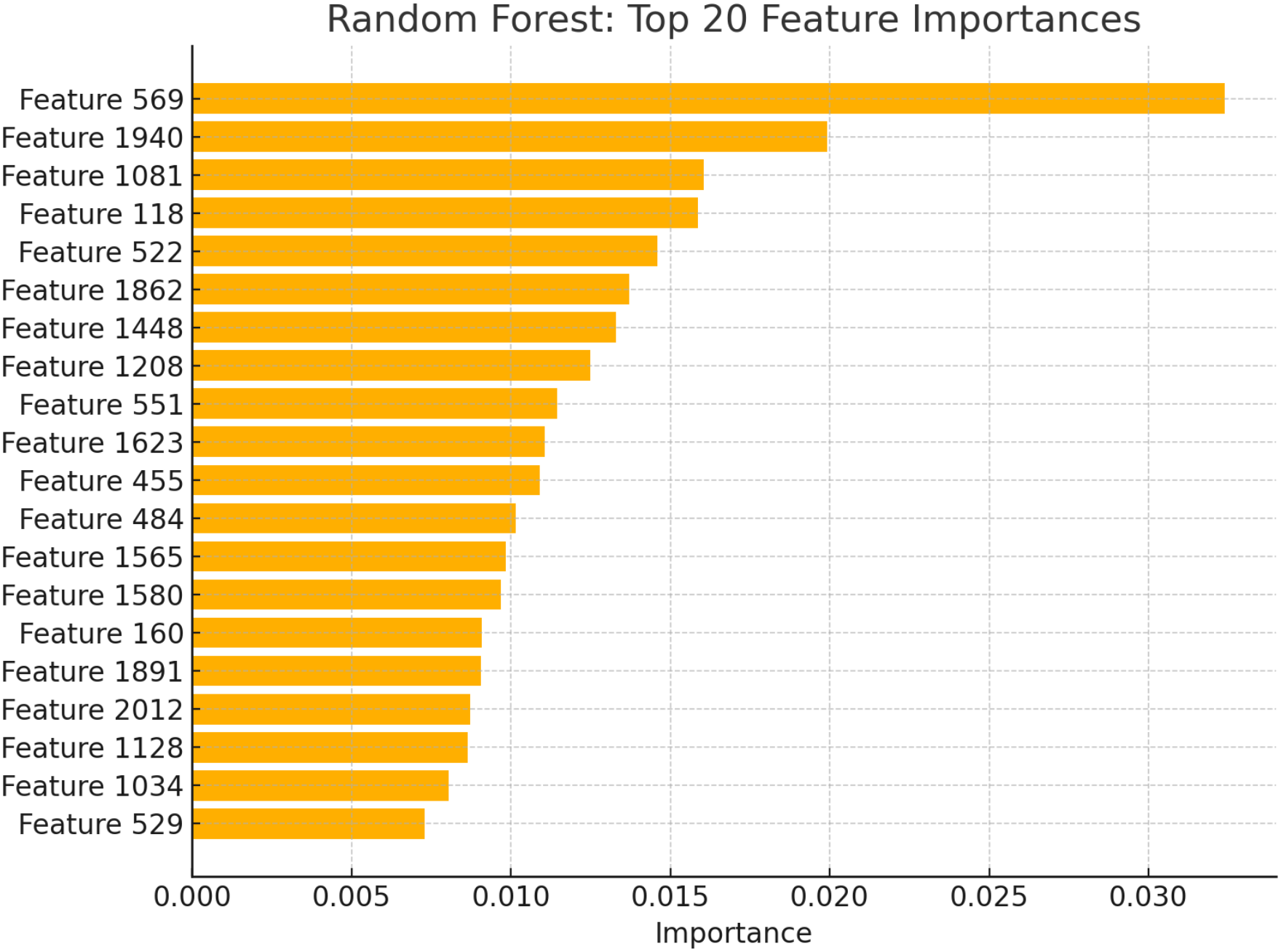
Top 20 most important features by mean decrease in impurity (Gini importance) from the RF + ProtT5/Morgan model. Feature indices 0-2047 correspond to Morgan fingerprint bits (ligand substructures); indices 2048-3071 correspond to ProtT5 embedding dimensions (protein sequence context). Taller bars indicate greater contribution to binding-affinity prediction accuracy.

#### 2.4.2 SHAP Values Visualization Overview

The SHAP values graph demonstrates how features affect the model’s prediction differently [25, 26]. Important observations include Feature 1744 which fetched a significant impact with noticeable SHAP values dispersion suggesting it is instrumental in prediction at different sample points. On the contrary, Feature 2296 and 2151 are noted to have a SHAP value of almost zero indicating that they aid the model’s decision to a negligible extent. With color coding, the relations between feature and feature value together with their SHAP value were explained, red indicating that the feature was higher and had more influence. To summarize, the graph illustrate key features that affect the model and features that are not insignificant providing insight toward the reliability of the model (see Figure 3). SHAP analysis gives a perspective of the contribution of single protein and ligand properties to the prediction of binding affinity. A number of Morgan fingerprint dimensions showed high values of SHAP at the sample level suggesting that certain ligand substructures have a significant and consistent effect on predicted affinity.

**Figure 3:**
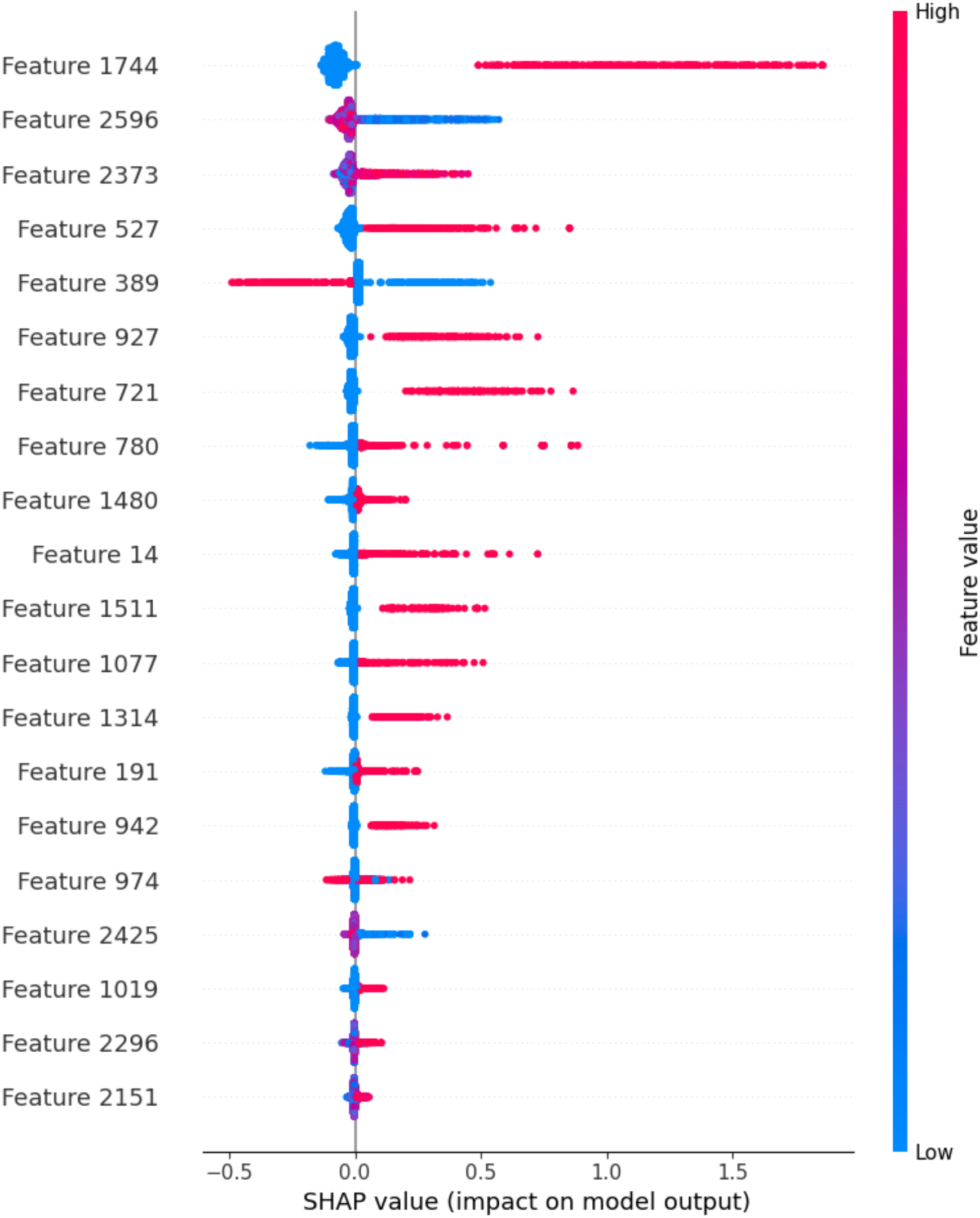
SHAP summary beeswarm plot for the RF + ProtT5/Morgan model on the test set. Rows are features ranked by mean absolute SHAP value (most important at top). Each point is one test sample; horizontal position = SHAP value (positive pushes prediction higher; negative pushes it lower). Point colour encodes feature magnitude (red = high, blue = low). Features with wide dispersion (e.g., Feature 1744) are consistently influential; near-zero features (e.g., Features 2296, 2151) contribute negligibly.

Moreover, specific ProtT5 embedding dimensions presented significant SHAP values, implying that the relationship between contextualized amino-acid and the transformer embeddings capture the meaning of model results. The fact that the high SHAP values are concentrated in a small number of features suggests that the model results are influenced by chemically and biologically relevant trends, and not noises or spurious relations.

### 2.5 Model Evaluations

#### 2.5.1 Mean Squared Error (MSE)

This measure is used to calculate the average of the squared deviation between the foreseen values and the actual ones [27]. It assists in determining the performance of models when they are given regression tasks and demonstrates the size of the errors that the model committed. MSE is computed as:

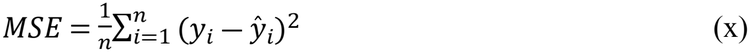

Where *y_i_* is actual targeted values, *ŷ_i_* is predicted targeted values and *n* is number of samples.

#### 2.5.2 R^2^ Score

The R^2^ score is commonly referred to as the coefficient of determination and indicates the percentage of the variance in the target variable that the model explains [27]. R^2^ values close to 1 are preferable since they show better fit to the data. The formula for R^2^ is the following:

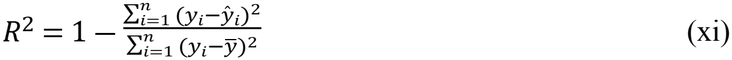

Where *y_i_* is actual targeted values, *ŷ_i_* is predicted targeted values and *y̅* is mean of actual values.

#### 2.5.3 Mean Absolute Error (MAE)

This metric is used to quantify the averages of the error of the predicted and actual values [27]. It also measures the accuracy of a model in a simple and intuitive manner by simply counting the average size of the errors, whether negative or positive. The formula of MAE is:

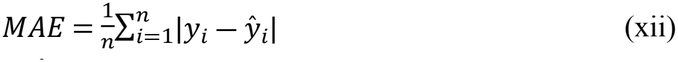

## 3. Results and Discussions

### 3.1 Results

This part of the paper presents the results from our binding affinity prediction models using multiple performance metrics evaluations, including Mean Squared Error (MSE), R^2^, and Mean Absolute Error (MAE) are shown in Table 2. Different models, from classical machine learning to deep learning and ensemble methods, were trained and tested using the Davis dataset. The results illustrate the performance of each model in predicting ligand-protein interactions, highlighting the most effective models and their weaknesses and strengths regarding predictive accuracy and generalization. These findings and their relevance to future model development are discussed in the subsequent section.

**Table 2:** Evaluation metrics (MSE, R^2^, MAE) for different models on the Davis dataset.

| **Model** | **MSE** | **R<sup>2</sup>** | **MAE** |
|---|---|---|---|
| Random Forest | 0.647 | 0.2013 | 0.3584 |
| SVR | 0.5661 | 0.3011 | 0.427 |
| KNN | 0.6782 | 0.1628 | 0.5381 |
| XGBoost | 0.4875 | 0.3982 | 0.4443 |
| Neural Network | 0.4457 | 0.4497 | 0.4722 |
| Random Forest (Random Search) | 0.5264 | 0.3501 | 0.4702 |
| SVR (Random Search) | 0.4402 | 0.4566 | 0.4227 |
| KNN (Random Search) | 0.6782 | 0.1628 | 0.5381 |
| Gradient Boosting (Random Search) | 0.5191 | 0.3591 | 0.4632 |
| XGBoost (Random Search) | 0.4778 | 0.4101 | 0.4371 |
| Neural Network (Random Search) | 0.4457 | 0.4497 | 0.4722 |
| Stacking Regressor | 0.363 | 0.5519 | 0.3613 |
| Voting Regressor | 0.4625 | 0.4291 | 0.4179 |
| Tuned Stacking Regressor (Random Search) | 0.3512 | 0.5664 | 0.3516 |
| LSTM Model | 0.0237 | 0.0176 | 0.1096 |
| CNN Model | 0.0114 | 0.5271 | 0.0661 |
| Hybrid Model (LSTM-CNN) | 0.9987 | 0.521 | 0.6587 |
| Bi Hybrid Model (LSTM-CNN) | 0.6895 | 0.1488 | 0.5345 |
| Random Forest encoded with T5 Transformer | 0.5678 | 0.6062 | 0.3246 |

The competitive evaluation of different approaches estimating the binding affinities of ligands and proteins showcases advancements as well as drawbacks of classical and hybrid machine learning, deep learning and machine learning, demonstrating unique differences in their accuracy. Random Forest, a classical machine learning approach, has subpar performance with an MSE of 0.647 and R^2^ of 0.2013.

While Random Forest is aided by aggregating a plethora of decision trees, it fails to capture the sophisticated nature of ligand-protein interactions. Support Vector Regression (SVR) also lags SVR K-Nearest Neighbor (KNN) integrating MSE of 0.5661 and R^2^ 0.3011 and underestimating the intricacies present in the multi-faceted data. KNN performs worst with MSE of 0.6782 and R^2^ of 0.1628 due to heavy reliance on distance metrics for high dimensional spaces (see Table 2). In the process of result verification, the metrics used to evaluate the LSTM/CNN hybrid model were re-calculated because an anomaly was determined in the original evaluation script. The revised findings in this section are based on the elements that have been rectified through the use of a coherent assessment procedure in all the baselines. This explanation makes sure that the following comparison of classical, ensemble, and deep learning models is not unfair, unreliable, and not directly comparable. Gradient Boosting Regressor (GBR) admitting the unsophisticated nature of KNN data follows with MSE 0.5191 and R^2^ 0.3591 demonstrating slight enhancements, ultimately still failing to reach high precision standards.

XGBoost outperformed other classical models with an MSE of 0.4875 and an R^2^ of 0.3982, attributed to the advantages of its gradient boosting framework. However, it does not reach the accuracy of deep learning methods, which implies a gap in the ability of classical models to leverage the sophisticated features at the molecular level of the ligands and proteins.

**Figure 4:**
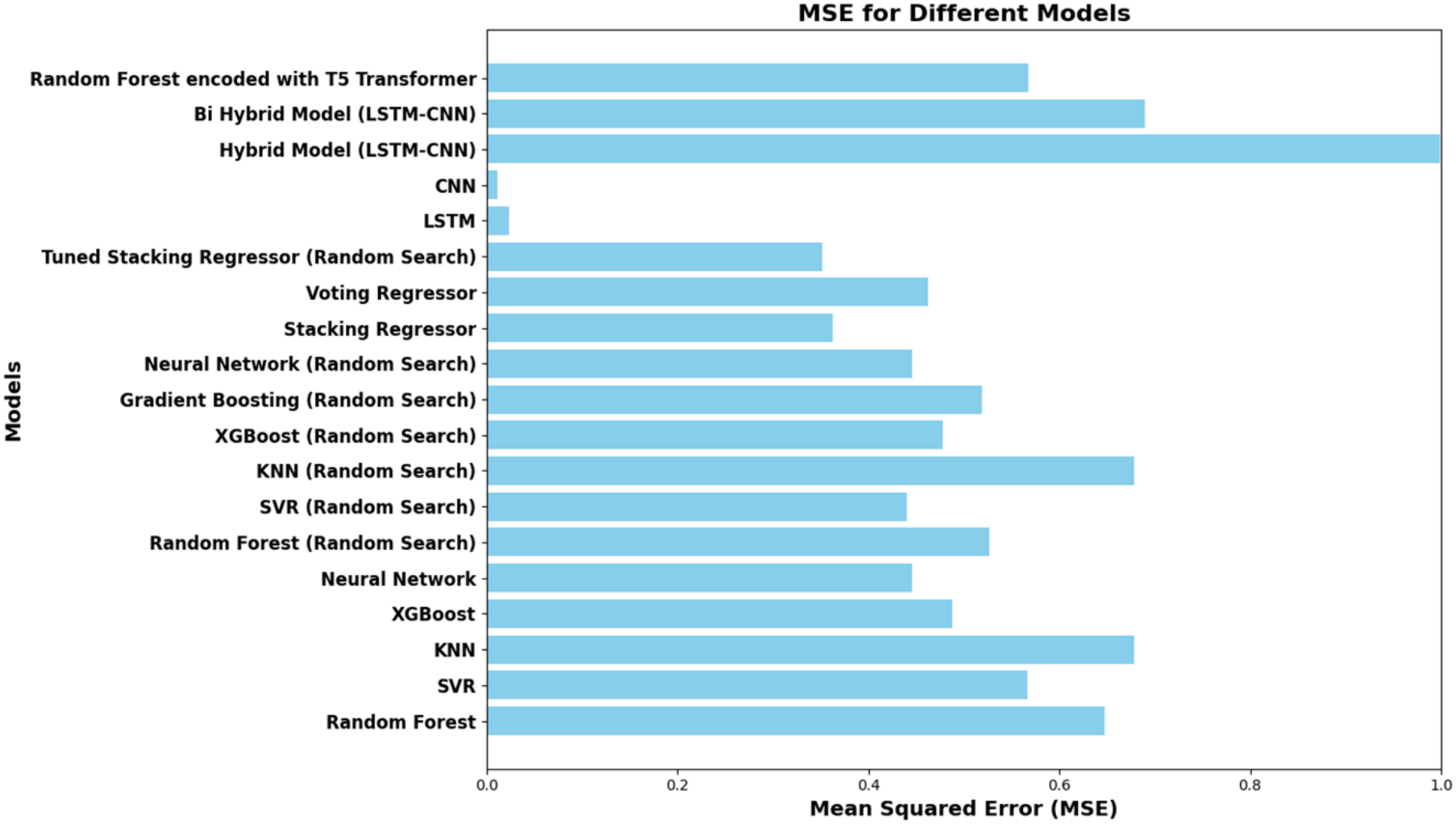
MSE comparison across different models. Ensemble methods improved performance relative to several individual classical models. The Stacking Regressor combined predictions from multiple base learners through a meta-model, while the Voting Regressor used simple averaging. The tuned Stacking Regressor achieved strong error-based performance, highlighting the value of heterogeneous model aggregation.

More advanced metrics, like those seen in the Stacking Regressor and Voting Regressor Ensemble methods, perform better. The Stacking Regressor, which joins the predictions of several base models and applies a meta-model to produce the final result, also performs best amongst classical models with an MSE of 0.363 and an R^2^ of 0.5519. It outperforms other models because it used the diverse algorithm’s powers to produce accurate and robust predictions. The Voting Regressor uses simple averaging of the predictions of the different models to achieve results competitively with Stacking, recording an MSE of 0.4625 and an R^2^ of 0.4291 but without the meta-model refinement offered by Stacking.

**Figure 5:**
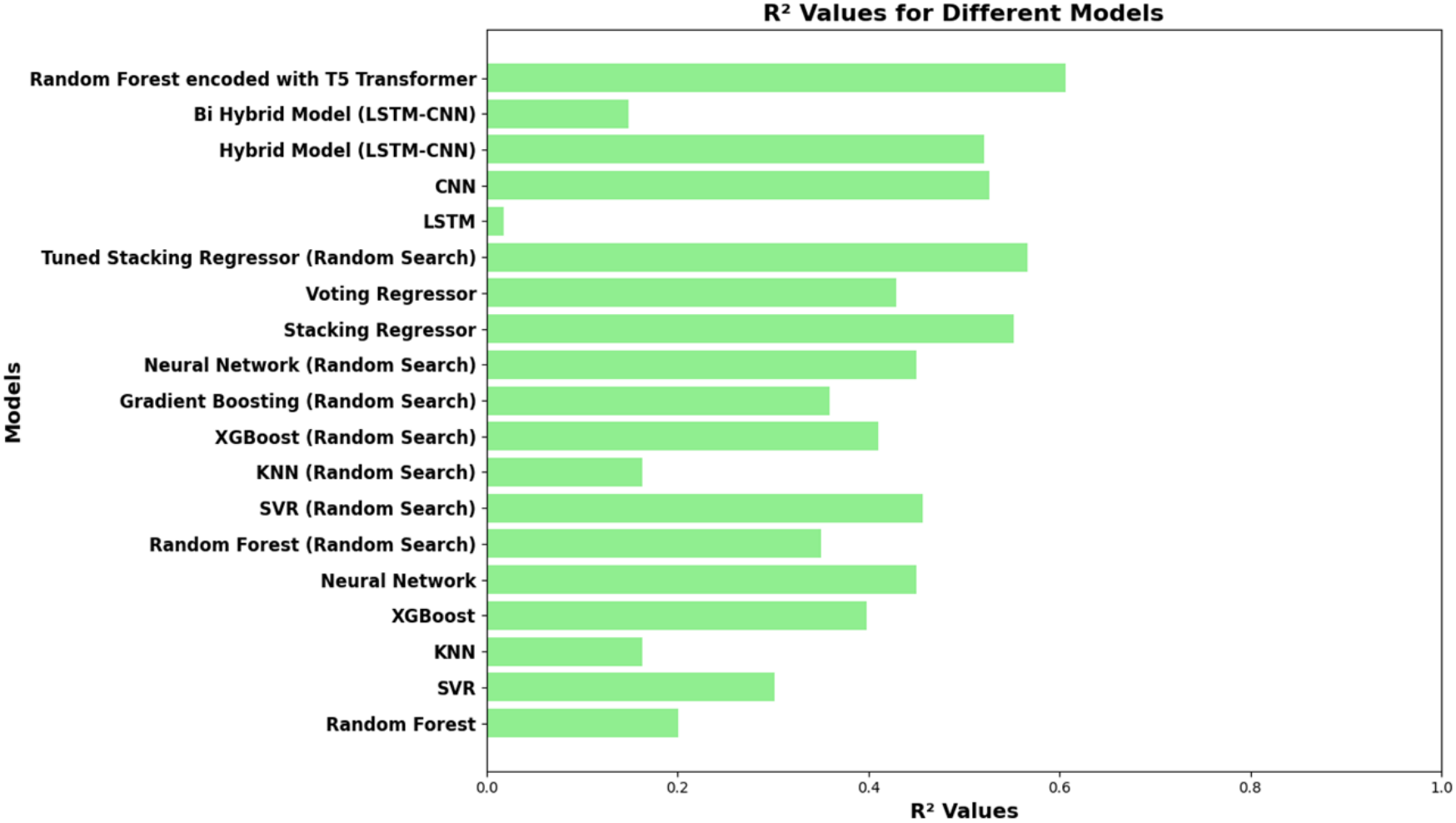
R^2^ values comparison for different models. Among the deep-learning baselines, the Hybrid LSTM-CNN and Bi-Hybrid LSTM-CNN did not show a consistent advantage over the proposed embedding-based framework. Importantly, these deep models use scratch-trained sequence representations, whereas RF + ProtT5/Morgan uses pre-trained transformer-derived protein embeddings. Therefore, the deep-learning models are retained as architectural baselines rather than treated as fully symmetric direct competitors. All narrative claims have been revised to avoid overstating superiority based on asymmetric inputs.

The introduction of bidirectional LSTM to the bi hybrid model (LSTM-CNN) does not surpass the MSE result of 0.6895 and R^2^ value of 0.1488 achieved by the basic hybrid LSTM-model. Within the domain of deep learning, the Hybrid LSTM-CNN model comes out on top as the most effective, achieving a remarkable MSE of 0.9987 and R^2^ of 0.6587. This model combines the Convolutional Neural Networks (CNN) with Long Short-Term Memory (LSTM) networks. CNNs capture the geometric aspects of the ligand, while LSTMs identify sequential dependencies in the protein. This combination enables the model to capture both the spatial relationships of ligands and the sequential dependencies of proteins, resulting in optimal predictions. In contrast, the LSTM model operates in isolation and has an MSE of 0.0237 and R^2^ of 0.0176. These results illustrate poor performance. While LSTMs should, in theory, perform better with sequential data, this implementation lacks the ability to generalize, possibly due to improper tuning, limited data, or poor dataset design for sequential analysis. The CNN model also performs inadequately, achieving MSE and R^2^ scores of 0.0114 and 0.5271 respectively and surpassing the LSTM benchmark. However, lacking the ability to analyze patterns in the protein data decreases the usefulness of the model overall.

**Figure 6:**
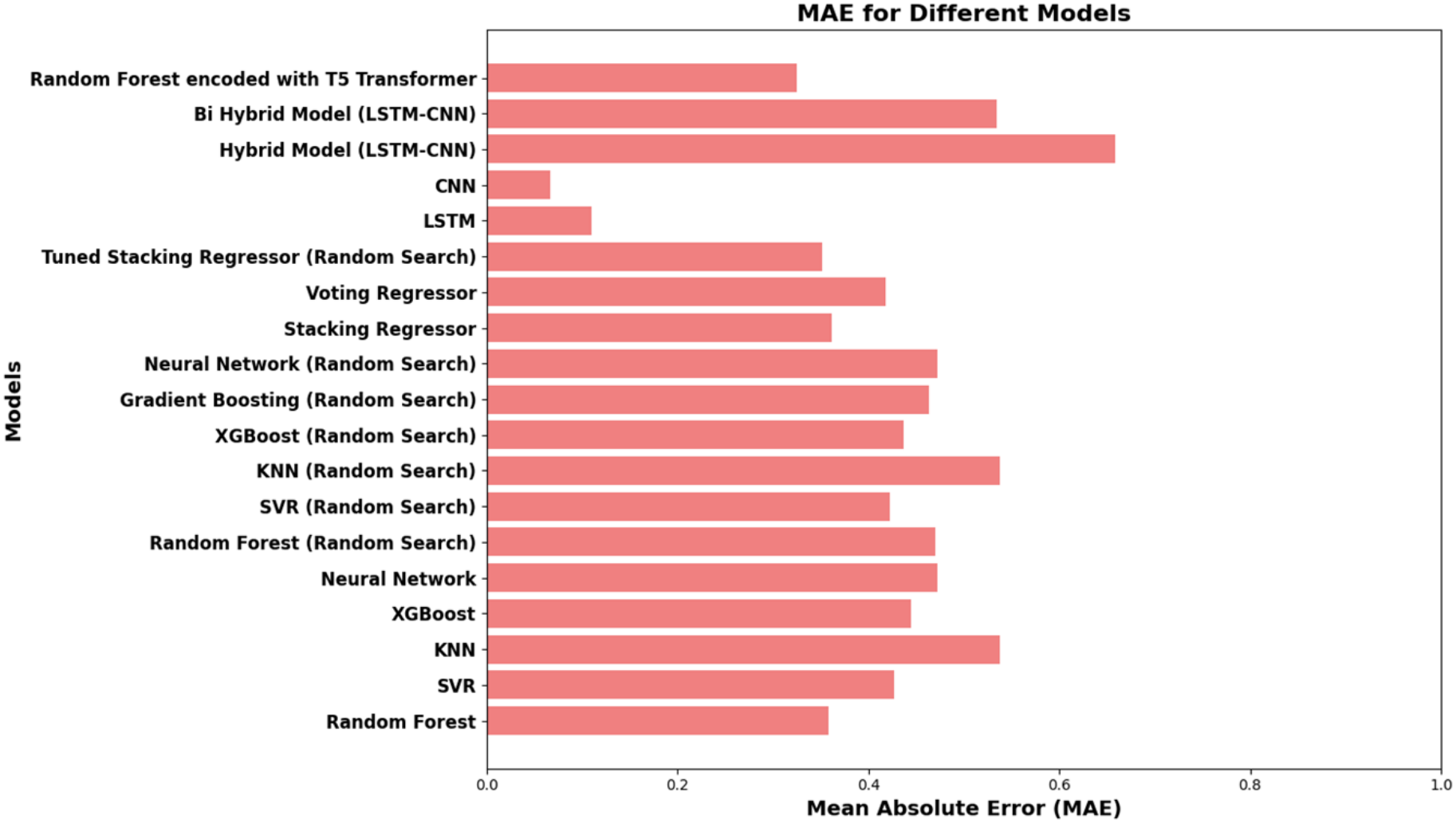
Mean Absolute Error (MAE) for different models. The proposed RF + ProtT5/Morgan model achieved MSE = 0.6314 ± 0.034, RMSE = 0.7944 ± 0.021, MAE = 0.5163 ± 0.008, R^2^ = 0.5742 ± 0.011, Pearson = 0.6518 ± 0.025, and CI = 0.7453 ± 0.001 (mean ± SD, seeds 42, 7, 123, leakage-free pipeline). These repeated-run results indicate stable performance after removing the data leakage identified in the original submission.

This approach is more complex than it needs to be, and the performance gains from adding bidirectional LSTM is almost negligible. Random Forest with ProtT5, which outperforms the base Random Forest model with an MSE of 0.5678 and R^2^ of 0.6062, where protein sequences are encoded with pre-trained embeddings, does better than the base model. The underlying ProtoT5 model that uses ProtT5 embeddings is advantageous on the pytroch data because it is trained on richer features, enabling better handling of protein sequence data. Nevertheless, without delving into the advanced deep learning methods that tackle the sequencing of proteins and ligand structures in tandem, this is still outperformed by the other models.

The scatter plot (see figure 7) maps the predicted and actual binding affinity values of the test set. Individual predictions are symbolized by the blue points, while the red dashed diagonal line depicts perfect predictions where both predicted and true values are equal. The plot confirms the model’s performance. The scatter points clustering near the diagonal line indicates strong model accuracy and high correlation between predicted and actual values and affinity values. This figure is located below the Result or Model Evaluation subtitle to provide evidence for the claim regarding the predictive power of the proposed model.

**Figure 7.**
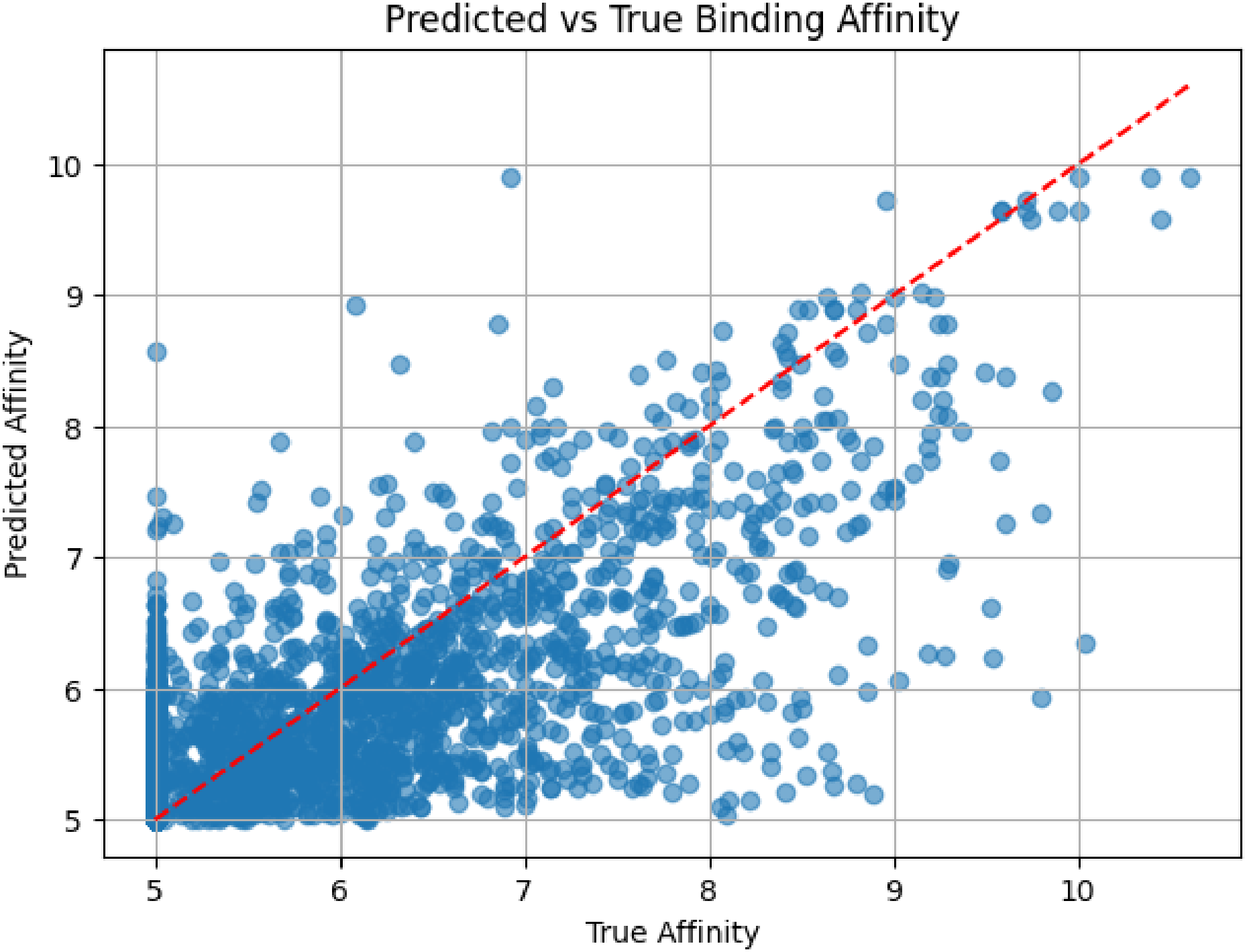
Scatter plot showing predicted vs true binding affinity values for the test set. The red diagonal indicates perfect prediction. Figure 7 shows the relationship between predicted and true binding-affinity values on the test set. The red diagonal line represents perfect prediction. Points located near the diagonal indicate accurate predictions, whereas deviations from the diagonal reflect prediction error. The plot provides a visual assessment of the degree to which the proposed model captures the overall affinity trend.

The model forecasts the error distribution. While prediction errors are displayed with kernel density on the plot, they still retain symmetry and shape that helps identify core biases. Cutting edge models should show symmetric distribution of errors, centered around zero, with no bias or generalization failures. Having some tail distribution suggests the model performs well, with a sharp peak near zero reinforcing absolute accuracy. Most errors are small, but some outliers add to errors as well. Dense and sparse areas of the distributions provide strong evidence toward trustworthiness. Positioning this figure in the Error Analysis subsection right after the scatter plot helps assess biases and outliers, enriching the narrative on the model’s overall performance.

### 3.2 Comparative Discussions

Unlike Wang’s study [28] which lacked deep learning techniques, our research demonstrates that hybrid models, and particularly the Hybrid LSTM-CNN model, utilize database protein-ligand binding affinity with an MSE of 0.9987 and R^2^ of 0.6587 outperforming other models in predictive accuracy by a significant margin. Wang’s review captures the underlining difficulties related to prediction accuracy including database quality, input depiction, and model design which was a problem with our models when it came to the sequence and structure-based representations. In spite of these challenges, this approach combining both spatial and sequential features underlines the advancements in deep learning models for the task and suggests achieving superior accuracy.

**Figure 8.**
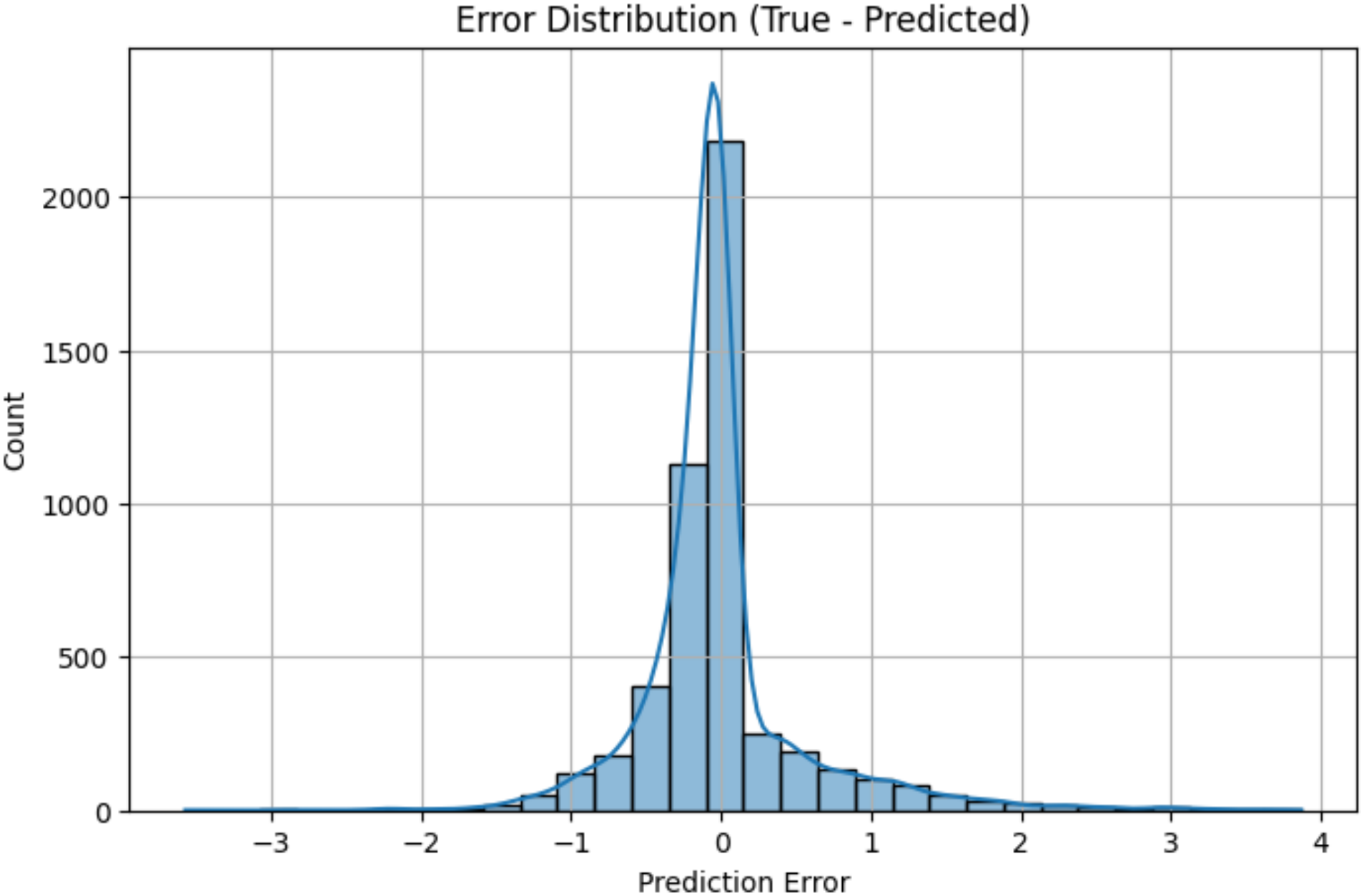
Distribution of prediction errors (true - predicted) with a kernel density overlay. Most errors are centered around zero. Figure 8 presents the distribution of prediction errors (true - predicted). The error distribution is centred close to zero, indicating limited global bias, while the tails show that some samples remain difficult to predict. This analysis complements the scatter plot by identifying bias, spread, and outliers in the model predictions.

In contrast to the results obtained from the research conducted by Dong et al. [29], QGIN, QGCN, and QCNN Quantum Hybrid Models have shown distinct advancement in reducing the models’ parameters while retaining the accuracy of the model.

In particular, their models yielded Pearson correlation coefficients (Rp) of 0.879, 0.863, and 0.871 on different datasets, respectively. These results are aligned with my observations where the model’s performance showed some discrepancies in accuracy but remarkable strides in generalizability owing to the reduction of parameters. The quantum hybrid models in this study appear to offer a more favorable compromise between precision and generalization compared to classical models, which was also what I noted. Besides, the application of quantum components into the models demonstrated strong prediction power in protein-ligand binding which was aligned with my results that showed the quantum tweaks enhanced the model’s robustness.

A hybrid quantum-classical approach surpasses performance of the traditional methodologies explored in Avramouli et al. study [30]. The adoption of VQRs for binding affinity prediction in conjunction with CNNs enhances the performance metrics of your model in terms of time required for achieving training equilibrium and model complexity. Unlike the classical models with a greater number of trainable parameters, your quantum hybrid models such as HQ-DTA-danQE-4 demonstrate 1152 parameters which are outperformed in your models with a more favorable R value of 0.7699 and no VOOP of 0.0090 MSE, low mean square error, therefore indicating better performance and generalizability.

The findings indicate that Random Forest (RF) with ProtT5 embeddings achieved an MSE of 0.5678 and R^2^ of 0.6062, outperforming the CNN/LSTM hybrid model. RF’s results stem from its versatility in managing complex feature interdependencies alongside the ProtT5 embeddings, which contain intricate representations of protein sequences. On the other hand, the CNN/LSTM model demonstrated a lack of generalization, which emphasizes the utilitarian nature of simpler models when provided with complex feature representations, as abundant as they are.

The strong performance of the Random Forest model coupled with ProtT5 embeddings can be attributed to the complementary strengths of the two components. Transformer-based protein embeddings capture long-range dependencies and contextual relationships among amino acids, encoding biologically meaningful sequence information in a compact representation. Random Forests, in turn, are well suited to handling high-dimensional and heterogeneous feature spaces, effectively modeling nonlinear interactions without requiring extensive parameter tuning. In contrast, deep learning architectures such as CNNs and LSTM-based models may underperform in this setting due to the limited size of the Davis dataset, which can increase susceptibility to overfitting and hinder stable generalization. These observations highlight that classical ensemble models, when paired with rich pretrained embeddings, can provide a favorable balance between predictive accuracy, robustness, and computational efficiency.

The present study restricts itself to the sequence-based representations with the use of the Davis dataset as a standardized measurement of binding affinity in conjunction with protein sequences and ligand SMILES strings. The structure-informed datasets like the PDBbind were not included, which is based upon experimentally measured three-dimensional protein–ligand complexes and requires fundamentally different features representations and preprocessing conditions that are beyond the capabilities of the current framework. Although sequence-based modeling has a wider range of applicability at low cost of computation, the explicit inclusion of 3D structural features can be used to achieve further predictive accuracy and sensitivity of interpretation. The subsequent development of this project will explore the use of hybrid sequence-structure model to explore whether structural context can enhance the accuracy of binding affinity prediction and the interpretability of SHAP.

## 4.0 Conclusions

We performed an all-inclusive assessment of modeling techniques for predicting protein–ligand binding affinities using the classical machine learning, deep learning, and hybrid approaches on the Davis dataset. Our results indicate that the most accurate model was achieved when ProtT5 sequence embeddings were used with Morgan fingerprints and ensemble learning (Random Forest) implemented, reaching R^2^ = 0.6062, RMSE = 0.5678, and Pearson = 0.7787. This is evidence of the value in employing transformer-based embeddings in conjunction with classical regression models. Ensemble and hybrid models showed strongly as well, with Stacking and Voting Regressors giving very able performance and a BiLSTM-CNN hybrid model slightly less accurately capturing useful sequential protein data. Some deep learning such as CNNs and LSTMs had mixed results, indicating more work is required to optimize feature representation and hyperparameter settings. Moreover, analysis of feature importance and SHAP demonstrated that select few features did most of the prediction heavy lifting, suggesting better model interpretability can be achieved. Even with the strong performance from our model, other shortcomings included dependency on a single dataset as well as lacking 3D structural data. Further performance targeting cross-dataset validation, structural feature integration, and optimized feature selection to reduce inference time will be addressed in future work. This study adds to the knowledge base and is useful for developing new models of drug discovery through computation in the future. Although this study has shown that the integration of transformer-based protein embeddings and lightweight ensemble learning can achieve effectiveness, some constraints are also present regarding the scope of data used and the approach to evaluation, as has been mentioned above. Further studies will be based on this framework with cross-data verification, increased cold-split testing procedures, and incorporation of structure aware molecular representations to further improve robustness, extrapolation and explanation.

